# Impaired Proteostasis and 4-phenybutyrate-based Restoration in *GABRG2* Associated Epileptic Encephalopathy

**DOI:** 10.64898/2026.11.27.769286

**Authors:** Emmett Casteel, Ria Eda, Aiden Delahanty, Brayden Zhang, Debbie Song, Audrey Haas, Kirill Zavalin, Melissa Deleeuw, Jing-Qiong Kang

## Abstract

**Objective:** GABA_A_ receptor subunit gene mutations are frequently associated with epilepsy including Dravet syndrome. We previously identified that 4-phenylbutyrate (PBA) alone or in combination with Diazepam can effectively enhance GABAergic neurotransmission and mitigate seizures in *Gabrg2^+/Q390X^* knockin mice. Here we report on a novel disease mechanism, impaired proteostasis and PBA-based restoration.

**Methods:** We used both cell and mouse models expressing the mutant γ2(Q390X) subunit as our model system. We determined the proteasome activity, chaperone expression in both total and different cellular compartments such as endoplasmic reticulum (ER) and cytosol with sucrose discontinuous fractionation and microsome isolation in conjunction with biochemical assays in a *Gabrg2^+/Q390X^* mice to determine the baseline proteostasis and effect of PBA *in* remodeling endoplasmic reticulum network protein.

**Results:** We found that it is a common phenomenon that the truncated γ2 subunits form abnormal high molecular mass protein complexes (HMMPCs) in the cells. The HMMPCs likely entrap the wild-type partnering subunits and ER chaperones. In addition to impaired GABA_A_ receptor biogenesis and trafficking, the existence of the mutant γ2 subunits disturbed proteasome and chaperone activity in the ER. This disturbance of proteostasis is age-dependent toward failure.

**Significance:** The findings from this study reveal the impaired proteostasis as a novel mechanism in genetic epilepsy and establish proteostasis restoration as a promising therapeutic strategy. In combination with previous study that PBA upregulates the wild-type GABA_A_ receptor function and mitigates seizures in the same mouse model, this study directs a promising novel therapeutic target for epilepsy linked to GABA_A_ receptor mutations. The study indicates that pharmacological interventions such as PBA and genetic approaches involving augmentation of endoplasmic reticulum (ER) chaperone expression may restore ER proteostatic homeostasis, improve receptor folding and trafficking, leading to seizure control and other neurobehavioral rescue.

**Key Points:**

- The mutant γ2 subunit forms abnormal high molecular mass protein complexes
- The mutant γ2(Q390X) protein disturbed ER protein degradation machinery.
- The mutant γ2(Q390X) protein stressed proteasome activity.
- 4-phenylbutyrate activated ER network proteins and facilitate the mutant protein degradation in the *Gabrg2^+Q390X^* mice.
- The entrapped wild-type subunit was relieved by PBA and chaperone augmentation

## Introduction

Genetic variants affecting γ-aminobutyric acid type A (GABA_A_) receptors represent a major etiology of developmental and epileptic encephalopathies (DEEs)^1–4^. Our previous studies demonstrated that epilepsy-associated mutations in GABA_A_ receptor subunits frequently impair receptor folding, assembly, and trafficking, leading to reduced cell-surface expression and compromised GABAergic neurotransmission^5^. Certain mutations, particularly those generating truncated subunits, cause mutant proteins to accumulate in the endoplasmic reticulum (ER) and exert dominant-negative effects on wild-type partnering subunits. These findings established defective receptor biogenesis and intracellular trafficking as important pathogenic mechanisms underlying GABA_A_ receptor-associated epilepsy. However, whether the accumulation of mutant receptor proteins also disrupts the broader ER proteostasis machinery, thereby amplifying cellular dysfunction, remains poorly understood.

The *GABRG2* gene encodes the γ2 subunit, an essential component of most synaptic GABA_A_ receptors^6–8^. The γ2 subunit is required for benzodiazepine modulation by targeting the α-γ interface. The γ2 subunit contributes to receptor assembly, trafficking, synaptic localization, and benzodiazepine sensitivity. Among disease-associated *GABRG2* variants, premature termination codons can generate truncated γ2 proteins that are misfolded and retained within the endoplasmic reticulum (ER). The γ2(Q390X) variant, associated with severe epilepsy, produces a truncated subunit that exhibits defective trafficking and exerts dominant-negative effects on wild-type receptor subunits. Studies using *Gabrg2^+/Q390X^* knockin mice have demonstrated spontaneous seizures, impaired inhibitory neurotransmission, and abnormalities in GABA_A_ receptor expression and trafficking. These findings suggest that the pathogenic consequences of truncated γ2 subunits extend beyond the loss of functional receptors and may involve disruption of intracellular protein quality-control machinery.

The ER is responsible for the folding, assembly, and quality control of newly synthesized membrane proteins, including GABA_A_ receptors. ER-resident molecular chaperones facilitate protein maturation, whereas terminally misfolded proteins are targeted for degradation through ER-associated degradation and the ubiquitin–proteasome system. The coordinated activity of these pathways maintains cellular proteostasis and prevents the accumulation of aberrant proteins. When protein folding or degradation capacity becomes compromised, misfolded proteins may accumulate, form abnormal high-molecular-mass complexes, and interfere with the maturation of other proteins. Although defective receptor trafficking and ER retention have been extensively studied in GABA_A_ receptor-associated DEEs, whether mutant receptor subunits disrupt the broader ER proteostasis network, and whether such disturbances progress with age, remains poorly understood.

4-Phenylbutyrate (PBA) is a small molecule known as chemical chaperone that has been investigated for its ability to improve protein folding^4^, reduce ER stress^9^, and promote the trafficking of selected misfolded proteins. We previously demonstrated that PBA, administered alone or in combination with diazepam^9^, enhanced GABAergic neurotransmission and mitigated seizures in *Gabrg2^+/Q390X^* knockin mice. These findings provided evidence that pharmacological modulation of protein homeostasis could improve receptor function and seizure outcomes. However, whether the therapeutic effects of PBA involve restoration of the broader ER proteostasis machinery, in addition to improving GABA_A_ receptor biogenesis and trafficking, has not been established.

In the present study, we investigated the effects of the truncated γ2(Q390X) subunit on intracellular proteostasis and examined whether PBA modifies the associated molecular abnormalities. Using cellular models and *Gabrg2^+/Q390X^* knockin mice, we combined subcellular fractionation and biochemical analysis of high-molecular-mass protein complexes, ER microsome isolation, and assessments of proteasome activity and ER-entrapped molecular chaperone expression. We further examined age-dependent changes in these pathways to determine the association of mutant protein accumulation and impairment of proteostatic capacity. Our findings identify a previously underrecognized disturbance of ER protein homeostasis in DEEs associated with mutant GABA_A_ receptor subunits and provide a mechanistic rationale for therapeutic strategies aimed at restoring proteostasis.

## Materials and Methods

### Mice

All animal experiments were approved by the Institutional Animal Care and Use Committee of Vanderbilt University Division of Animal Care. The *Gabrg2^+/Q390X^* knockin mouse was developed and characterized in our previous studies. Mice used in the study were crossed with C57BL/6J mice for at least eight generations and were between 2 and 16 months old.

### GABA_A_ receptor subunit cDNAs

The cDNAs encoding human GABA_A_ receptor α1, β2, and γ2 subunits were as described previously. The *GABRG2(Q390X)* mutation was generated using the QuikChange site-directed mutagenesis kit (Stratagene) and was confirmed by DNA sequencing. FLAG-tagged γ2 subunit or HA-tagged plasmids were generated as previously described^10^.

### Cell cultures and transfection

Human embryonic HEK 293T cells were cultured in Dulbecco modified Eagle medium (DMEM), supplemented with fetal bovine serum (FBS) to a final concentration of 10% FBS and 1% penicillin/streptomycin. The cells were seeded in 60-mm^2^ cell culture dishes at a density of 4× 10^5^ 24 h before transfection. A total of 3 μg cDNA was used in transfection except specified otherwise. Polyethylenimine (PEI) transfection, which was used at a ratio of cDNA to PEI of 1:2.5, was performed as previously described.

### Drug treatment in cell cultures and in mice

For PBA treatment in HEK293T cells, the stock solution of PBA (2□mol) was dissolved in dimethylsulfoxide (DMSO). The most optimal dosage (2 mmol·L^−1^) and duration (24 h) were identified in previous studies ^11^ and used throughout this study. Mice of both sexes at 2-17 months old were used in the study. In PBA treatment group, mice were dosed with PBA (100 mg/kg, i.p.) or vehicle for 7 days. The dose was chosen based on a dose–response experiment performed using increasing doses of PBA from 100 to 800 mg/kg to determine the most efficacious dose^11^. PBA solution was prepared by dissolving PBA in 0.9% normal saline and then titrating equimolecular amounts of PBA (Sigma, Madrid, Spain) and sodium hydroxide to pH 7.4. The working solution was stored at 4 °C.

### Live Microsome Purification in cells and mice

Microsomes were isolated from HEK 293T cells cultured in 100-mm^2^ dish due to the requirement of large number of cells based on our previous study^9^. A total of 9 μg cDNA was used. Five 100-mm^2^ dishes each containing ∼1.5 million transfected HEK cells were prepared for each experimental condition. Microsome isolation was performed using Sigma-Aldrich’s Microsome Isolation Kit (MAK340), and all steps were carried out at 4°C. DMEM was removed, and the cells were washed with phosphate-buffered saline (PBS). The cells were detached using a cell scraper, suspended in 5 mL PBS, and subsequently collected using a dropper/pipette. The cells were centrifuged at 1,000 × g for 5 min at 4°C, after which the supernatant was discarded, and the cell pellet was resuspended in 1.5 mL of ice-cold homogenization buffer (HB). The resuspended cells were then homogenized using 30 strokes of a prechilled Dounce Homogenizer. The homogenate was transferred to 1.5 mL centrifuge tubes, vortexed for 30 s, and centrifuged at 10,000 × g for 15 min at 4°C. The resulting supernatant was kept and centrifuged at 20,000 × g for 20 min. The resulting pellet (containing the isolated microsomes) was washed with HB and centrifuged at maxi-speed for 8.5 minutes. Following the removal of HB, the pellet was resuspended in RIPA buffer without protease inhibitors and checked for protein concentration using a Bradford protein assay.

### 20s proteasome activity assay

Proteasomal chymotrypsin-like activity was measured using the fluorogenic substrate succinyl-Leu-Leu-Val-Tyr-7-amino-4-methylcoumarin (Suc-LLVY-AMC) (ab107921). Cell or brain lysates from vehicle- and PBA-treated groups were prepared in pre-chilled lysis buffer to preserve proteasome activity. Equal amounts of total protein (30 μg) were incubated with Suc-LLVY-AMC in assay buffer containing Tris-HCl, MgCl, ATP, and DTT. Fluorescence resulting from AMC release will be monitored kinetically using a microplate reader at 380 nm excitation and 460 nm emission. Parallel reactions containing epoxomicin will determine the proteasome-specific component of substrate hydrolysis. 20s proteasome activity were calculated from the linear rate of fluorescence increase, normalized to total protein concentration, and compared across treatment groups.

### Immunohistochemistry

The brain sections were from freshly prepared brain tissues as in previous study^5,12^. Briefly, mice were not perfused, and the brains were directly blocked and fixed in 4% paraformaldehyde for 30 minutes. The brains were then maintained in a 30% sucrose solution before sectioning on a cryostat. The brains were sectioned at 15 to 30 µm. The sectioned tissues were stored at -20°C before staining. The brain slices were permeabilized with 0.4% triton for 10 minutes and blocked with 0.2%/0.2% BSA/Triton for one hour followed by immunoreaction overnight with specifically targeted antibodies. The slices were then gently washed with 0.1% BSA/PBA three times before incubating with secondary antibodies. The cell nuclei were labelled with TO-PRO-3 (Molecular Probes) with a 1:500 dilution for 1 hour. After washing, the slices were directly sealed with ProLong Gold antifade mounting medium (Molecular Probes). γ2 puncta quantification was performed within MAP2-positive regions where dendritic length exceeded 10 µm. γ2 puncta were counted in an area of 50 µm^2^. Three to five areas were quantified in each image, with the average of these counts taken as n = 1.

### Proteomics

Cell lysates from untransfected, wild-type, and mutant HEK293T cells were separated by SDS-PAGE. Following electrophoresis, the gel was stained and the protein band of interest at approximately 80–100 kDa was removed from each sample lane. These gel slices were subjected to proteolytic digestion, and the resulting peptides were analyzed by liquid chromatography–tandem mass spectrometry (LC-MS/MS) for protein identification.

### Data Analysis

For biochemistry experiments, subunit integrated density values (IDVs) were quantified on immunoblots by using the Quantity One or Odyssey fluorescence imaging system (Li-Cor). The IDVs were normalized to the loading control adenosine triphosphatase or β-actin first and then to the designated controls such as untransfected or wild-type depending on each experiment. The fluorescence intensity values were quantified by using ImageJ. Statistical analysis was performed using Prism 8 (GraphPad Software). Details on statistical analysis and experimental design, including tests performed, exact p-values, and sample sizes, are provided in the Results section describing each figure, or within the legend of each figure. All data values were expressed as mean ± SEM. Analysis of variance (ANOVA), including one-way and two-way ANOVA, unpaired Student t-tests, and one sample t test, were used. Post hoc and a priori Bonferroni comparisons or Tukey test was conducted to evaluate individual mean comparisons where appropriate. All analyses used an alpha level of 0.05 to determine statistical significance.

## Results

### *GABRG2* truncated subunit proteins formed abnormal high-molecular-mass protein complexes (HMMPCs) with variable protein abundance

To determine whether epilepsy-associated *GABRG2* truncation variants alter GABA_A_ receptor assembly and the expression of partnering subunits, we expressed wild-type or a series of truncated γ2 subunits (Figure 1A) together with α1 and β2 subunits in HEK293T cells. Immunoblotting revealed that, in addition to the expected monomeric species, truncated γ2 subunits formed abnormal HMMPCs, including dimeric and higher-order species (Figure 1B). These findings suggest that premature termination variants promote aberrant γ2 subunit protein oligomerization or aggregation.

**Figure 1.**
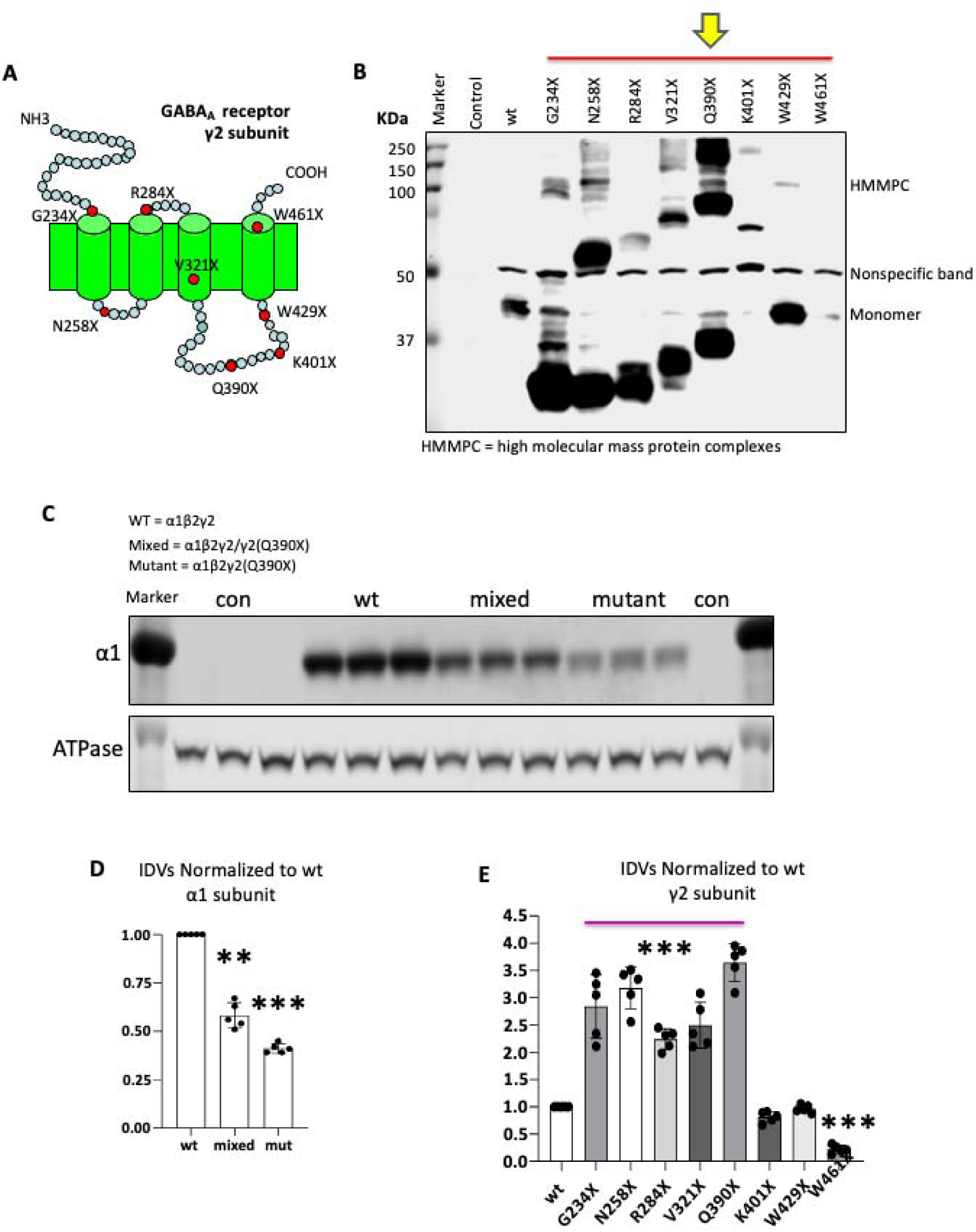
The *GABRG2* premature stop codon generating variants formed abnormal high molecular mass protein complexes and suppressed the expression of the wild-type partnering α1 subunit. **A.** The schematic presentation of the γ2 subunit truncation mutations. **B**. HEK293T cells were transfected with wild-type γ2 or γ2 truncation mutations, and wild-type α1 and β2 (total cDNA: 3 µg per 60 mm dish). Con is untransfected control. 48 hr after transfection, cells were harvested and lysed. Lysates were subjected to SDS-PAGE. Immunoblot for γ2 (1:1,000). Monomers of γ2 can be seen on the bottom half of the membrane, and dimers and larger multimers can be seen on the top half. γ2 runs slightly below the predicted size of 55 kDa, consistently running at ∼45 kDa. The band near 60 kDa is non-specific. C-D. Immunoblot for α1 (1:500) (C) and graph (D) showing integrated density values (IDVs) of the mixed (α1β2γ2/γ2(Q390X) and the mutant receptors (α1β2γ2(Q390X)) normalized to the loading control and then to the wild-type α1β2γ2 condition. C. Immunoblot for β2 (1:1,000) and graph of normalized IDVs. E. Graph showing integrated density values (IDVs) of the wild-type and the mutant γ2 subunit protein normalized to the loading control and then to the wild-type γ2 subunit. N = 5 different batches of cells. One-way ANOVA with post-hoc Tukey test. ** p < 0.01, *** p < 0.01. Values are expressed as mean ± S.E.M.

We coexpressed α1 and β2 subunit with the wild-type, the mixed representing the patient condition or the mutant γ2 subunits and determined protein abundance in cells (Figure 1C). Expression of γ2(Q390X) subunit was gene dose-dependently associated with reduced α1 subunit protein abundance, (Figure 1C, E). These findings are consistent with a dominant-negative effect of the truncated γ2 subunit on the expression or stability of its wild-type partnering subunits. Quantification of γ2 subunit protein abundance further demonstrated altered steady-state expression of the mutant subunit compared with wild-type γ2 (Figure 1D). Most truncated γ2 subunit protein abundance (G234X, N258X, R284X, V321X, Q390X) was increased while two of them (K401X, W429X) had no change, one (W461X) with reduced mutant protein abundance compared with the wild-type γ2 subunit. However, the partnering subunit like α1 subunit expression was reduced in the cells coexpressing the mutant γ2 subunit (Figure 1E) and the reduction was gene dose-dependent in which the mutant α1β2γ2(Q390X) receptor had more reduction of the α1 subunit than the mixed α1β2γ2/ γ2(Q390X) receptor condition. Together, these results indicate that *GABRG2* truncation variants generate abnormal protein complexes and compromise the biogenesis of partnering GABA_A_ receptor subunits.

### The γ2(Q390X) variant impaired GABA_A_ receptor subunit biogenesis in the endoplasmic reticulum of *Gabrg2^+/Q390X^* mice

We next investigated whether the abnormalities observed in transfected cells were also present in the brains of *Gabrg2^+/Q390X^* knockin mice. Immunofluorescence analysis of hippocampal sections from 8-month-old mice revealed increased γ2 subunit immunoreactivity in the soma by 3-fold in heterozygous mice compared with wild-type littermates (Figure 2A, B). We then determined the biogenesis of the receptor in the ER by isolating the live microsomes. Immunoblotting revealed altered γ2 protein species in microsomal preparations from *Gabrg2^+/Q390X^* mice, consistent with the presence of both wild-type and truncated γ2 subunits (Figure 2C, D). However, the HMMPCs were in lower abundance in contrast to the total level of HMMPCs in the HEK293T cells. Interestingly, the γ2 subunit in the heterozygous mice ran at two bands, suggesting impaired glycosylation (Figure 2C). The abundance of the partnering α1 subunit (0.51± 0.077) was also reduced in microsomal preparations from heterozygous mice (Figure 2E). These findings extend the observations in transfected cells and demonstrate that the γ2(Q390X) mutation disrupts GABA_A_ receptor subunit biogenesis within the ER-associated compartment in vivo. It is worth noting that the HMMPC level was much lower compared to those observed in cell model, suggesting a lower abundance of the mutant protein in mice may favor clearance or those HMMPCs may exist in other cellular organelles such as lysosomes, but this merits further elucidation.

**Figure 2.**
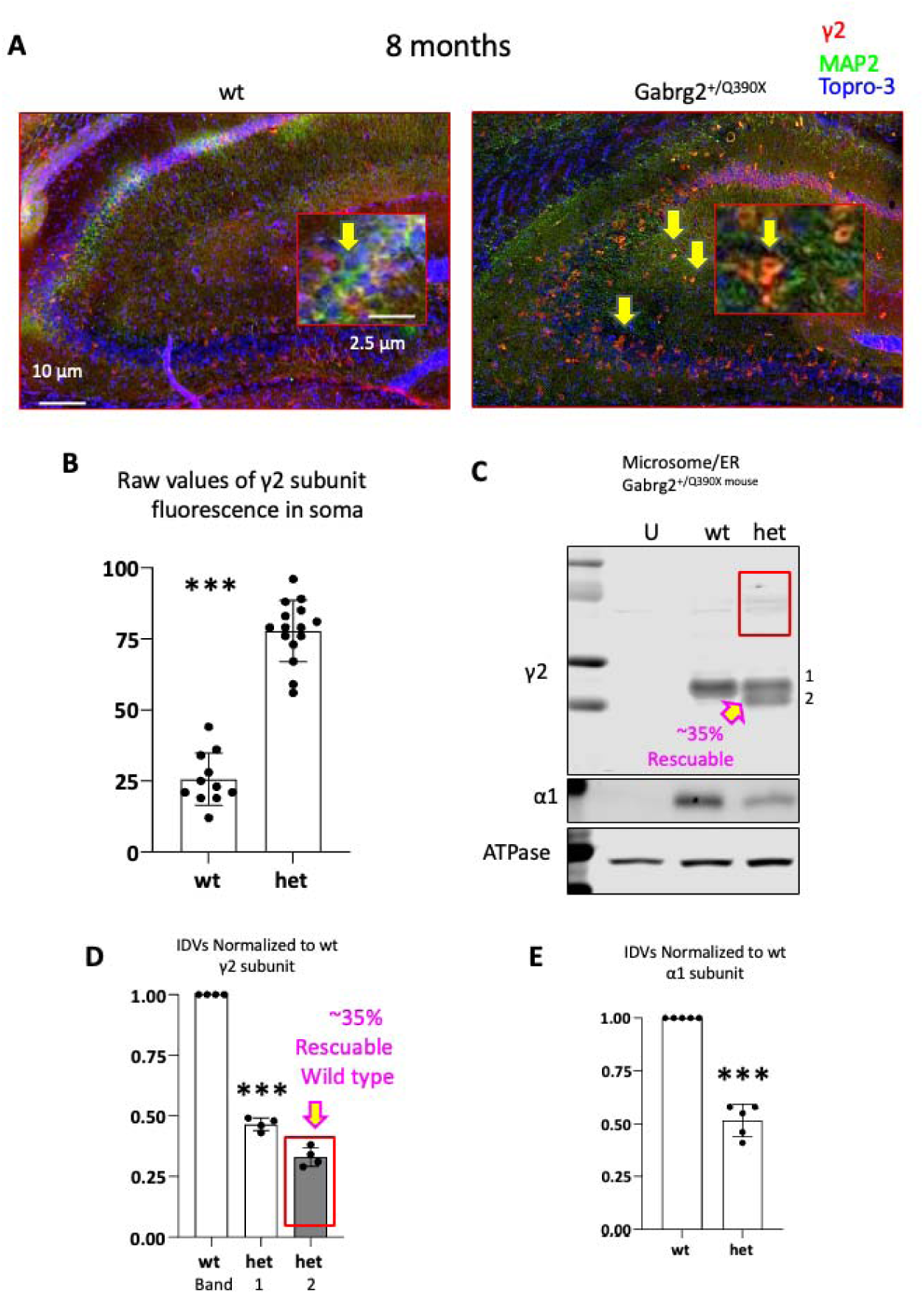
The biogenesis of the wild-type γ2 and α1 subunits in the microsomes from the heterozygous *Gabrg2^+/Q390X^* mice was retarded. **A.** Image showing a coronal brain section of hippocampus from a 8-month-old wild-type mouse and heterozygous *Gabrg2^+/Q390X^* mice stained with antibodies to γ2 subunit (red) and MAP2 (green) and with To-pro-3 (blue). Yellow arrows point the cell soma. B. The fluoscence intensity of γ2 subunit. C. Lysates of endoplasmic reticulum (ER) from the forebrain of wild-type and KI mice were subjected to SDS-PAGE and immunoblotted with antibody to γ2 subunit or α1 subunit. D-E. The protein IDVs of the γ2 subunit (D) or α1 subunit (E) in the het mice were normalized to the wild-type. In D, both band 1 and 2 in the het was measured. (n = 4 mice, mean ± SEM). Differences between littermates were analyzed by unpaired t test (*** p< 0.001 vs wt).

### Proteasome activity was dysregulated in an age-dependent manner in *Gabrg2^+/Q390X^* mice and was modified by PBA treatment

The accumulation of abnormal γ2 protein complexes may affect cellular protein degradation pathways. To investigate this possibility, we examined proteasome activity in subcellular fractions prepared from the forebrains of *Gabrg2^+/Q390X^* mice and wild-type littermates. Discontinuous sucrose gradient fractionation was used to separate cellular compartments, including the nuclei (P1) cytosolic S2 (S2) and synaptosome (SPM) fraction (Figure 3A). We determined the proteasome activity in each cellular fraction and identified that S2 had the highest level while the proteasome level was relatively low (Figure 3B). We identified that proteasome activity differed between wild-type and heterozygous mice, indicating that the presence of mutant γ2(Q390X) protein was associated with altered protein degradation capacity (Figure 3B). Further analysis of the S2 fraction across different ages revealed age-dependent changes in proteasome activity in heterozygous mice (Figure 3C).

**Figure 3.**
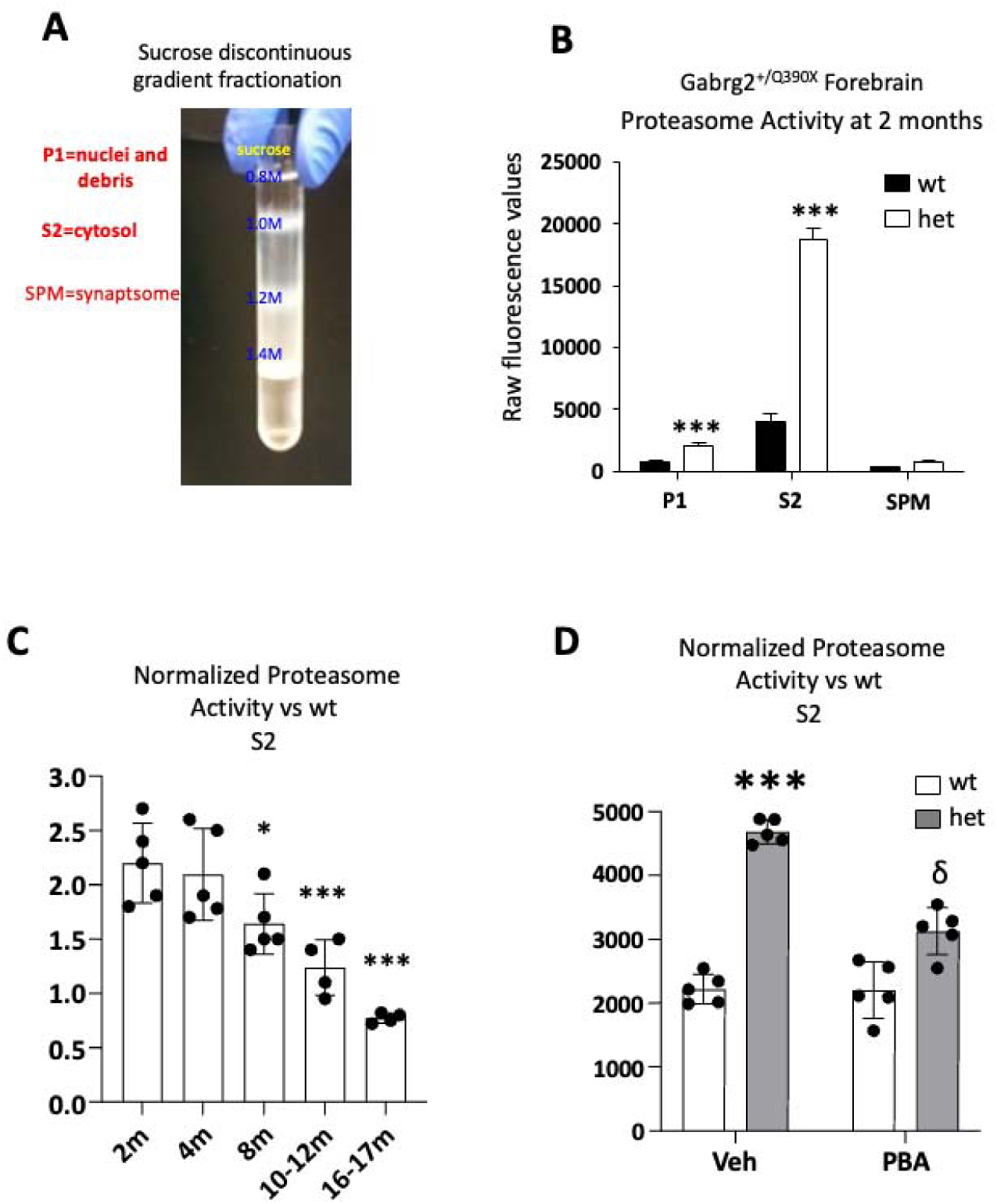
The proteasome activity in the heterozygous Gabrg2^+/Q390X^ mice was bidirectionally disturbed. **A-D**, The forebrains of *Gabrg2^+/Q390X^* heterozygous mice between 2-4 months old were subject to sucrose discontinuous gradient fractionation. **A**. Tube showing different fractionation of forebrain tissue after sucrose fractionation. The fractionation of cytosol (S2) was the supernatant after removal of cellular nuclei, debris and crude membranes. **B**. Proteasomal activity from equal amount of protein from different fractionations was measured in the 2 months (B old mice (C). **C**. Proteasomal activity from S2 from different age groups of het mice were measured. (n = 4-5 mice, mean ± SEM). **D**. Mice were treated with vehicle or 4-phenylbutyrate (100mg/kg, ip, single, daily) for 7 days before forebrain harvest for sucrose fractionation. Differences among littermates were analyzed by one way ANOVA followed by two-tailed paired t test (In B, *** p< 0.001 vs wt; In **C**, * p< 0.05; *** p< 0.001 vs 2 months old (2m; in D, *** p< 0.001 vs veh; δ vs het in Veh.

We next examined whether 4-phenylbutyrate (PBA), previously shown to improve GABAergic neurotransmission and reduce seizures in *Gabrg2^+/Q390X^* mice, could modify proteasome activity. Mice received PBA (100 mg/kg, intraperitoneally) or vehicle once daily for 7 days before forebrain fractionation. PBA treatment significantly altered proteasome activity compared with vehicle treatment (Figure 3D), supporting the possibility that PBA influences protein quality-control and relieves the burden on proteasomes in the cells.

### Proteasome activity was correlated with the abundance of mutant γ2(Q390X) subunit protein

To further investigate the relationship between mutant γ2 protein accumulation and proteasome function, we examined proteasome activity in HEK293T cells expressing wild-type γ2 or epilepsy-associated γ2 truncation variants. Expression of mutant γ2 subunits altered proteasome activity compared with wild-type γ2 expression (Figure 4A), suggesting that proteasomal dysregulation is associated with the presence of abnormal γ2 proteins. We next varied the amount of γ2(Q390X) subunit plasmid cDNAs while maintaining a constant total amount of transfected cDNA. Proteasome activity changed with increasing γ2(Q390X) expression (Figure 4B), indicating a relationship between mutant protein burden and proteasomal function. These findings suggest that proteasomal responses to mutant γ2 subunit protein accumulation are dynamic rather than static and that the consequences of the mutation for protein quality control evolve with age.

**Figure 4.**
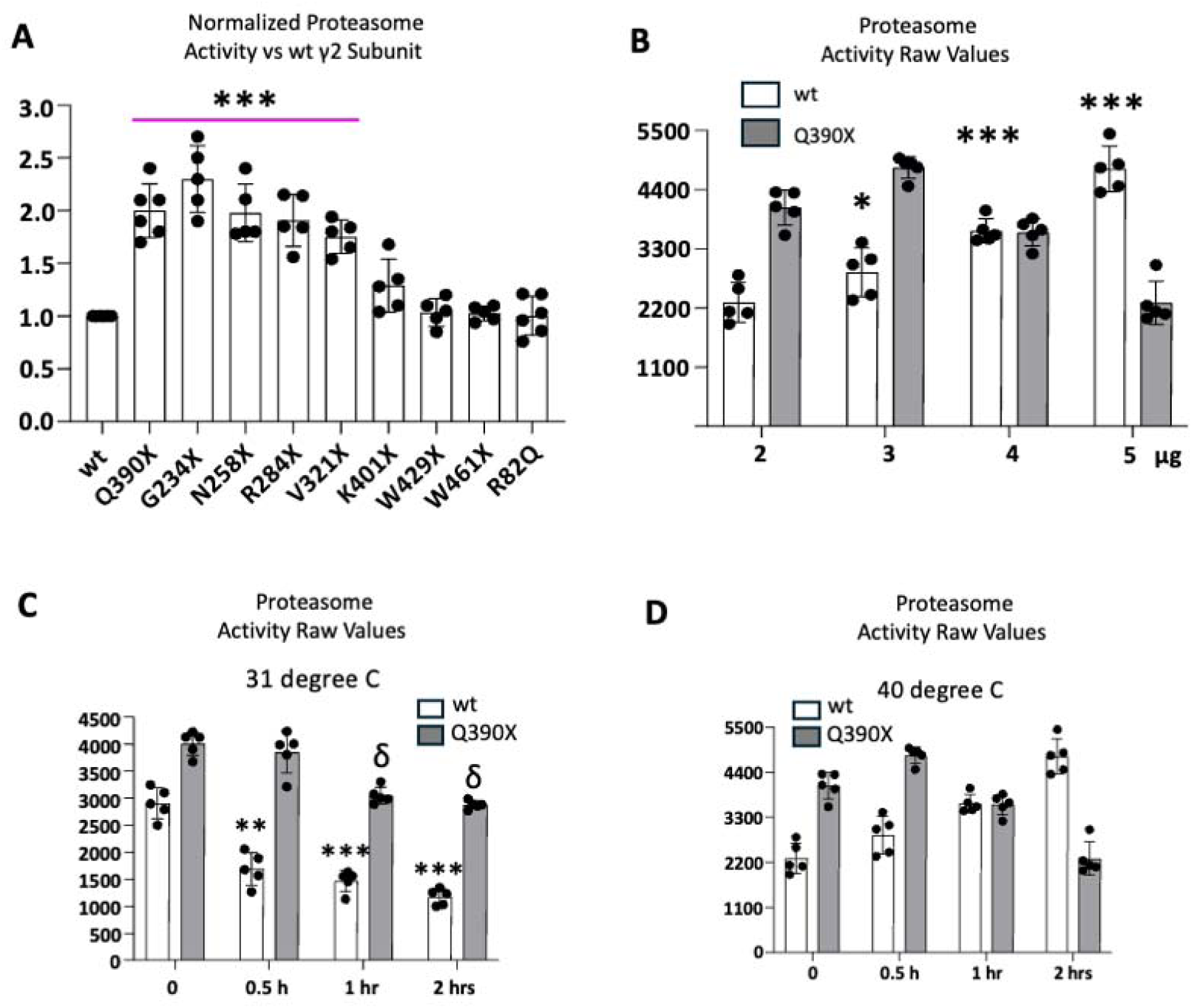
The activation of proteasome activity was correlated with the steady state level of the mutant γ2(Q390X) subunit. **A**. HEK293T cells were transfected with wild-type γ2 or γ2 truncation mutations (total cDNA: 3 µg per 60 mm dish). Proteasome activity was measured from equal amount of total protein (30 μg) from cells expressing the wild-type or the mutant γ2 subunit. **B.** HEK293T cells were transfected with wild-type γ2 or γ2(Q390X) mutation at different cDNA concentrations. The total cDNAs were 8 μg and were normalized with the empty vector pcDNA in the lower concentrations. The proteosome activity in the 30 μg of total protein lysates were measured. **C-D.** HEK293T cells were transfected with wild-type γ2 or γ2(Q390X) mutant subunit (3 μg) for 48 hours at 37°C and then incubated **at** 31°C (**C**) or 40°C (**D**) for up to 2 hrs. (N = 5 batches of transfection, mean ± SEM). Differences among littermates were analyzed by one way ANOVA followed by two-tailed paired t test. In A-B, * p< 0.05; *** p< 0.001 vs wt 0.5μg; δ δ δ P<0.001 vs Q390X 0.5 μg.

### Proteasome activity was higher in the cells expressing the mutant γ2 subunit and could not be quiescent in the cells with mutant γ2(Q390X) subunit protein

We first determined the baseline proteasome activity in the cells expressing the wild-type or the mutant γ2 subunits. We found that the proteasome activity was higher in the HEK293T cells expressing the mutant γ2 subunits with high HMMPCs (Figure 1B) and correlates with the total γ2 subunit protein abundance (Figure 4A). We then determined if the proteasome activity was increased with the total amount of ER retained protein by expressing the wild-type or the mutant γ2(Q390X) subunit with different cDNA amount (Figure 4B). Both the wild-type and the mutant γ2(Q390X) subunit dose-dependently increased the proteasome activity but the proteasome activity failed to further increase at 8μg. Because *GABRG2* mutations are frequently associated with febrile seizures and extended seizure phenotypes, we then explored the relationship of proteosome activity and altered temperatures. Cells expressing wild-type or mutant γ2 subunits were exposed to either 31°C or 40°C following initial expression at 37°C. Cells were transferred to either 31°C or 40°C for up to 2 hours, and proteasome activity was subsequently measured (Figure 4C, D). Proteasome activity was lowered at 31°C (For wt: 2907 ± 287 at 0 hr, 1691.8 ± 303.01 for 0.5 hr; 1467.8 ± 197.325 at 1 hr; 1173.1± 149.05 at 2 hr; For Q390X: 4010.6 ± 220.58 at 0 hr, 3849.8 ± 388.17 for 0.5 hr; 3049.4 ± 156.015 at 1 hr; 2875.0± 77.47 at 2 hr), but increased at 40°C in cells expressing the wild-type γ2 subunit but the cells expressing the γ2(Q390X) subunit had different response to temperature change (For wt: 2303 ± 371.824 at 0 hr, 2864.4 ± 456.23 for 0.5 hr; 3634.2 ± 223.64 at 1 hr; 4789.2± 424.863 at 2 hr; For Q390X: 4066.4± 326.37 at 0 hr, 4811.8 ± 203.64 for 0.5 hr; 3608.2 ± 250.63 at 1 hr; 2295.2± 403.81 at 2 hr.

### Mutant γ2(Q390X) protein complexes were associated with ER molecular chaperones and altered chaperone homeostasis

Because the ER coordinates the folding and assembly of GABA_A_ receptor subunits, we next investigated whether abnormal γ2(Q390X) protein complexes interact with molecular chaperones involved in protein quality control. HEK293T cells were transfected with α1, β2, and FLAG-tagged wild-type or mutant γ2 subunits. FLAG-associated protein complexes were isolated by immunoprecipitation and analyzed by Coomassie staining and proteomic analysis (Figure 5A, B).

**Figure 5.**
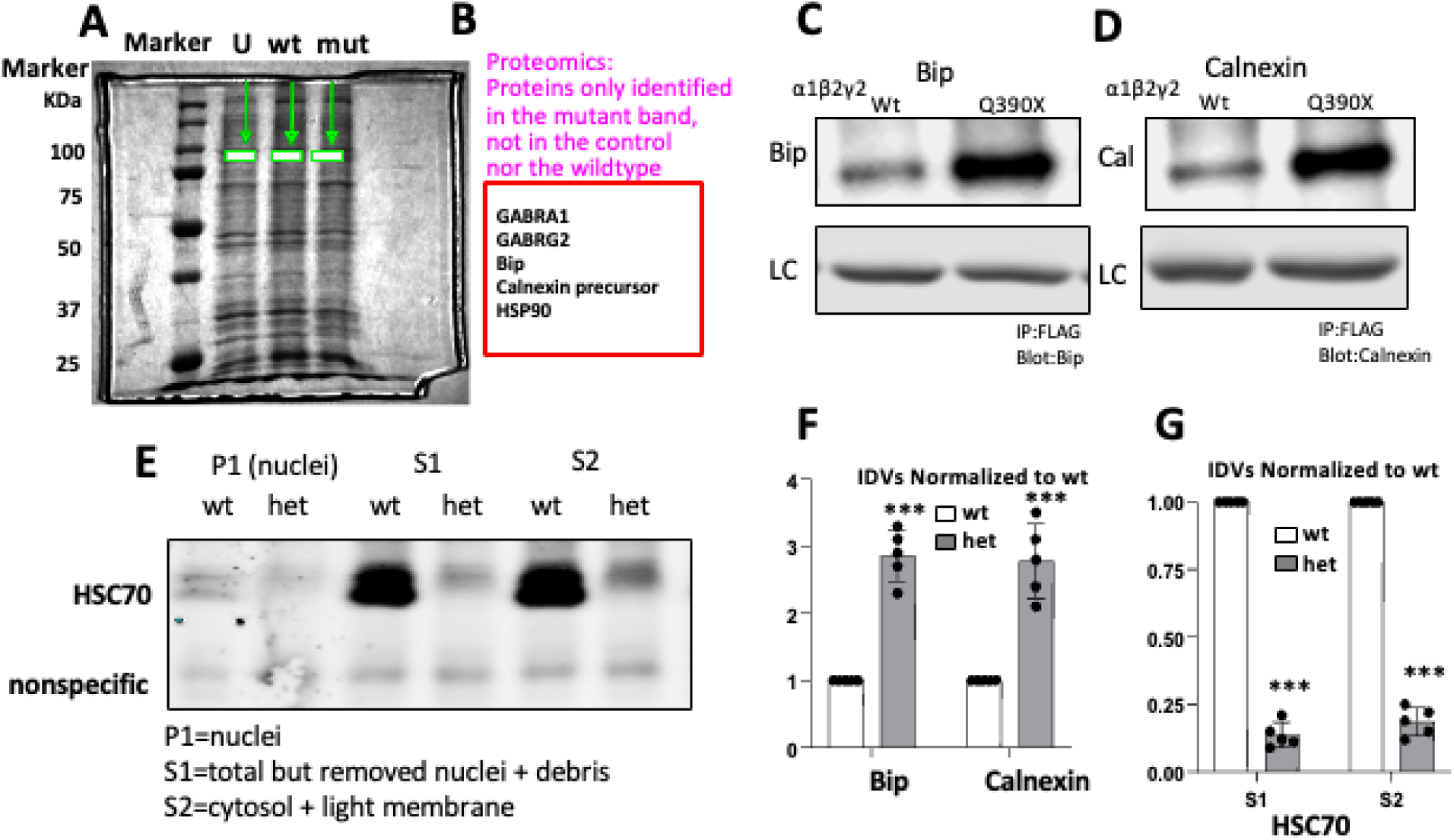
The mutant γ2(Q390X) entrapped the wild-type partnering subunits and endoplasmic chaperones. (**A-C**) Total lysates from HEK293T cells expressing α1β2γ2^FLAG^ subunits or α1β2γ2(Q390X) ^FLAG^ (total cDNA 3µg) were immunoprecipitated with FLAG beads, the protein was analyzed by the Coomassie Blue gel, the portion between 80 to 100 KDa in the untransfected (U), wild-type and the mutant lanes was exercised followed by proteomics (A). The proteins in high abundance were listed (**B**). C, Equal amount of the FLAG beads purified protein were immunoblotted with GRP78 (**C**) or calnexin (**D**) antibody. TheGRP78 and calnexin were normalized to the wild-type condition. In **E**, the forebrain of the *Gabrg2^+/Q390X^* knockin mice at 8 months old was subject to discontinuous sucrose fractionation. Equal amounts of the protein from S1 and S2 fractions were analyzed. . (**F-G**). Total amount of Bip and Calnexin (F) or HSC70 (G) protein IDVs were normalized to the wild-type conditions. In A,B, C, D and F, N= 5 batches of cells; in E and G, N=5 mice *** p< 0.001 vs wt.

Proteomic analysis identified molecular chaperones among proteins associated with γ2 subunit containing complexes. To further investigate these associations, we examined the ER-resident chaperones GRP78/BiP and calnexin in immunoprecipitated protein complexes. Immunoblotting demonstrated altered association of GRP78/BiP and calnexin with mutant γ2(Q390X) subunit containing complexes compared with wild-type γ2 subunit complexes (Figure 5C, D). These findings suggest that truncated γ2 subunit proteins engage ER protein-folding machinery abnormally and potentially deplete the functional stress molecular chaperones.

To determine whether chaperone entrapment by the mutant γ2 subunit were also present in vivo, we first used sucrose discontinuous subcellular fractionation as in our previous study ^12^ to separate different subcellular components and measured the proteasomal activity in nuclei (P1), the total supernatant without nuclei (S1) and cytosol and light membranes (S2) in the forebrains of 8-month-old *Gabrg2^+/Q390X^* mice and wild-type littermates. Immunoblotting of the S1 and S2 fractions revealed altered abundance or distribution of HSC70 in heterozygous mice (Figure 5E). Bip and Calnexin had increased association with the mutant γ2(Q390X) (wt=1 vs 2.86 for Bip and VS 2.78 for Calnexin) (Figure F). HSC70 was depleted in the cytosol of the mutant mice (wt=1 vs 0.136 for S1 (total+cytosol) and 0.186 for S2 (cytosol) (Figure 5G). These findings indicate that the γ2(Q390X) subunit is associated with broader changes in ER chaperone homeostasis beyond the GABA_A_ receptor channel itself.

### PBA upregulated ER chaperone abundance, whereas chaperone augmentation reduced mutant γ2(Q390X) high-molecular-mass complexes

We investigated whether pharmacological or genetic interventions could modify these proteostatic disturbances. We previously studied the PBA effect on wild-type and mutant γ2(Q390X) subunits together with α1 and β2 subunits in microsomal fractions from HEK293T cells. We here examined the effects of PBA on ER chaperones, (Figure 6A). Cells were treated with PBA (2 mM) or vehicle for 24 hours before microsome isolation. Immunoblotting demonstrated PBA increased abundance of the endogenous ER chaperone such as Bip and calnexin in the cells expressing the mutant receptors (1 vs ∼1.39 fold for Bip and 1 vs 1.32-fold) (Figure 6B-C). These findings suggest that PBA can enhance components of the ER protein-folding machinery in cells expressing mutant GABA_A_ receptors.

**Figure 6.**
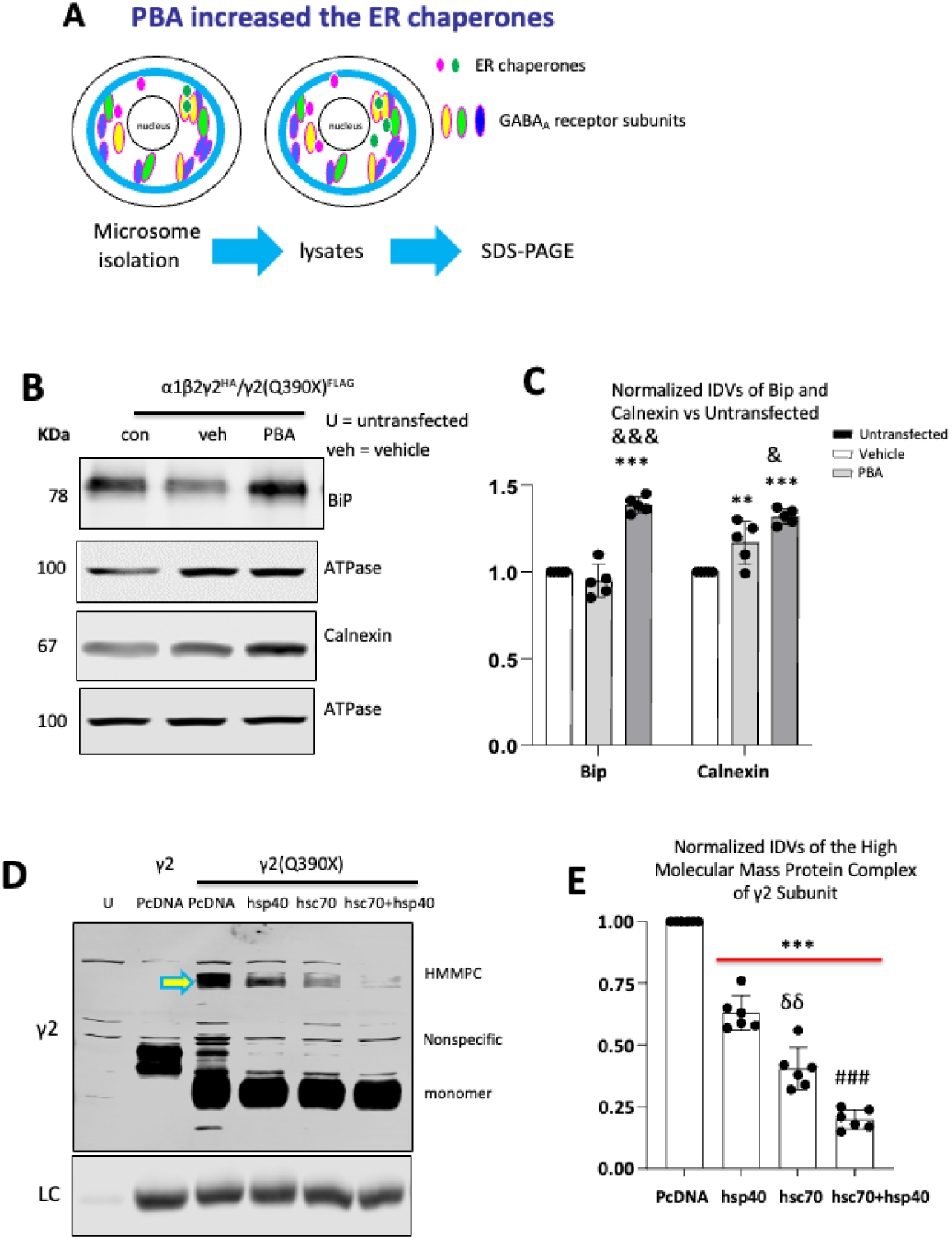
PBA upregulated the endogenous chaperones in the endoplasmic reticulum and chaperone augmentation reduced the mutant γ2 molecular protein complexes. (**A**). Schematic depiction of the procedure of microsome isolation, lysates preparation and SDS-PAGE. Lysates of microsome isolated from HEK293T cells expressing the α1β2γ2-HA/γ2(Q390X) receptors treated with vehicle (DMSO) or 4 phenylbutyrate (PBA 2mM) for 24 hrs. The lysates of microsome were analyzed with SDS-PAGE and the membrane was immunoblotted with antibodies that recognize the endogenous ER protein Bip or Calnexin. (**C**), the total Bip or Calnexin IDVs in vehicle or PBA treated were normalized to untransfected, (**D**), HEK293T cells were untransfected or transfected with the wild-type γ2 and PcDNA or the γ2(Q390X) in combination with cDNA, hsp40, hsc70 and hsc70 and hsp40 for 48 hrs. (**E**) The γ2 subunit high molecular mass protein complexes as the yellow arrow pointed were quantified. Values were expressed as mean ± S.E.M. In **C to E.** ***p < 0.001, **p < 0.01; PBA vs con (control). & P<0.05, P<0.001 vs Veh (vehicle) in Bip or Calnexin. N=5 batches of transfection in 6 different batches of cells.

We next investigated whether increasing molecular chaperone expression could directly influence the accumulation of abnormal γ2(Q390X) protein complexes. HEK293T cells expressing γ2(Q390X) were cotransfected with HSP40, HSC70, or both chaperones, and the abundance of γ2 HMMPCs was assessed by immunoblotting (Figure 6D, E). Chaperone augmentation reduced the abundance of mutant γ2(Q390X) high-molecular-mass complexes (HSP40 0.63; HSC70 0.41; HSC70+HSP40 0.20 vs PcDNA was taken as 1), indicating that increasing cellular folding capacity can alleviate the accumulation of abnormal mutant protein species. These findings provide complementary evidence that mutant γ2(Q390X)-associated proteostatic abnormalities are amenable to intervention. PBA increased ER chaperone abundance, whereas direct chaperone augmentation reduced abnormal mutant protein complexes (Supplementary Figure 1).

## Discussion

We here identify disrupted protein homeostasis as a previously underrecognized pathogenic mechanism associated with *GABRG2* truncation mutations in DEEs. Using cellular models and *Gabrg2^+/Q390X^* knockin mice, we demonstrate that truncated γ2 subunits form abnormal HMMPCs, reduce the abundance of wild-type partnering GABA_A_ receptor subunits, and are associated with disturbances in proteasome activity and ER chaperones. Importantly, these proteostatic abnormalities change with age, suggesting that the consequences of mutant protein accumulation extend beyond the initial defect in receptor biogenesis. This is consistent with our previous study that neurodegeration was observed in the mutant old but not young mice (XX). We further demonstrate that PBA modulates proteasome activity and increases ER chaperone abundance, whereas augmentation of HSP40 and HSC70 reduces the accumulation of abnormal γ2(Q390X) protein complexes. Together with our previous findings that PBA enhances GABAergic neurotransmission and mitigates seizures in *Gabrg2^+/Q390X^* mice (XX), these results support proteostasis restoration as a potential therapeutic strategy for genetic epilepsies caused by *GABRG2* mutations.

### Abnormal protein folding, oligomerization and the impaired proteostasis associated with *GABRG2* mutations

Previous studies of epilepsy-associated GABA_A_ receptor mutations have established impaired receptor folding, assembly, and intracellular trafficking as important mechanisms contributing to reduced inhibitory neurotransmission^5,12,13^. Here we demonstrated that the formation of HMMPCs by truncated γ2 subunits provides a potential mechanistic link between mutant protein accumulation and impaired receptor biogenesis. GABA_A_ receptor assembly requires coordinated folding and oligomerization of individual subunits within the ER. Aberrant interactions involving truncated γ2 subunit proteins may interfere with this process by retaining partnering subunits in nonproductive complexes or increasing their susceptibility to degradation. Reduced α1 subunit abundance was also observed in ER-enriched microsomal preparations from heterozygous knockin mice (Figure 2). These findings support a dominant-negative mechanism in which mutant γ2 subunit proteins compromise the homeostasis of the wild-type receptor subunits biogenesis in the ER. Such a mechanism could amplify the consequences of the original genetic defect by reducing the capacity of cells to process newly synthesized receptor proteins.

### Age-dependent proteasomal dysregulation suggests a dynamic response to mutant γ2 subunit protein accumulation

It is novel that we demonstrate that proteasome activity is altered in *Gabrg2^+/Q390X^* mice and changes with age. Reduced proteasome activity has been identified in neurodegenerative diseases such as Alzheimer’s disease^14^, Parkinson’s disease^15^, ALS^16^ and Huntington’s diseases^17^. The ubiquitin–proteasome system is essential for maintaining cellular protein homeostasis, particularly through the clearance of misfolded proteins generated during ER protein quality control. The accumulation of truncated γ2 subunits would be expected to increase demand on this system, potentially eliciting compensatory changes in proteasomal activity. Our findings suggest that the proteasomal response to mutant γ2 subunit accumulation is dynamic and may become dysregulated during disease progression. Altered proteasome activity in young mice may reflect an adaptive response to increased protein quality-control demands, whereas subsequent age-dependent changes may indicate that this response is not sustained. The observation that proteasome activity also changes with mutant γ2 subunit expression levels in cultured cells supports an association between mutant protein burden and the activity of cellular degradation pathways.

### Abnormal interactions between mutant γ2 subunit proteins and molecular chaperones may compromise ER protein quality control

Molecular chaperones are central regulators of protein folding, assembly, and degradation. Within the ER, BiP/GRP78 and calnexin facilitate the maturation of newly synthesized proteins and participate in the recognition of improperly folded substrates^18,19^. Our proteomic and co-immunoprecipitation analyses identified altered associations between mutant γ2(Q390X)-containing complexes and these chaperones, suggesting that truncated receptor subunits entrap the key elements of ER folding machinery. Persistent association of misfolded proteins with these ER chaperones may increase the demand for folding assistance and interfere with the efficient maturation of other proteins. In the context of GABA_A_ receptor biogenesis, such interactions could contribute to the reduced abundance of wild-type partnering subunits such as the α1 subunit as observed in the present study. Furthermore, alterations in BiP, calnexin, and HSC70 abundance or subcellular distribution in *Gabrg2^+/Q390X^* mice suggest that the effects of mutant γ2 proteins extend to multiple components of the proteostasis network.

### PBA and ER chaperone augmentation provide actionable approaches to proteostasis restoration

Our findings provide a mechanistic rationale for targeting protein homeostasis in GABA_A_ receptor-associated genetic epilepsy. PBA has been known as a chemical chaperone and modulator of cellular stress responses^20–23^, with reported effects on protein folding, trafficking, and degradation pathways. We previously demonstrated that PBA, alone or in combination with diazepam, enhances GABAergic neurotransmission and reduces seizures in *Gabrg2^+/Q390X^* mice^9^. The present study extends these observations by demonstrating that PBA also modifies proteasome activity in vivo and increases the abundance of endogenous ER chaperones in cells expressing mutant γ2(Q390X) receptors.

These effects suggest that the therapeutic actions of PBA may involve modulation of the cellular environment in which GABA_A_ receptors are synthesized and assembled. By increasing the abundance of ER folding machinery and influencing protein degradation pathways, PBA may improve the capacity of cells to process receptor subunits affected by mutant protein accumulation. Such effects could complement the previously demonstrated enhancement of functional GABA_A_ receptor expression and inhibitory neurotransmission. We previously showed that PBA reduced the γ2(Q390X) HMMPCs^9^. The reduction of γ2(Q390X) HMMPCs following HSP40 and HSC70 augmentation provides additional evidence that abnormal mutant protein accumulation can be modified by manipulating the chaperone machinery. Unlike PBA, which may affect multiple cellular pathways, direct augmentation of molecular chaperones offers an approach for examining the contribution of specific protein-folding systems to mutant protein homeostasis. Since HSP40 and HSC70 primarily participate in cytosolic chaperone networks, their effects on mutant γ2 subunit complexes suggest that protein quality-control mechanisms beyond ER-resident chaperones may influence the accumulation or clearance of abnormal receptor proteins.

Together, these findings support pharmacological and genetic modulation of proteostasis as complementary therapeutic approaches. However, the present experiments do not establish that increased chaperone abundance directly mediates the antiseizure effects of PBA. Further studies involving selective manipulation of individual chaperones and proteasomal pathways will be necessary to define the mechanisms responsible for functional rescue.

### Therapeutic implications for genetic epilepsies associated with GABA_A_ receptor mutations

Current antiseizure medications primarily act by modifying neuronal excitability or neurotransmission. Our findings suggest that targeting protein quality-control pathways may offer an alternative strategy aimed at upstream cellular abnormalities. This approach may be particularly relevant to variants that produce stable but misfolded or truncated receptor proteins capable of interfering with wild-type receptor biogenesis. In these cases, restoring proteostatic capacity could potentially improve the maturation of functional GABA_A_ receptor subunits while reducing the accumulation of abnormal protein complexes. Importantly, this strategy may be applicable to selected mutations in other GABA_A_ genes that share similar defects in folding, assembly, or trafficking.

### Limitations of this study

Several limitations should be considered despite the promise of PBA as treatment option in preclinical models and in human patients^24,25^ ^26–30^. First, a mutation only causes defect in channel kinetics may respond differently. Second, although the association of mutant γ2 subunit proteins with ER chaperones supports altered protein quality control, direct evidence of chaperone sequestration or GABA_A_ receptor channel functional depletion is lacking. Third, the relationship between age-dependent proteasomal dysregulation and disease severity on inhibitory neurotransmission and seizure outcome remains to be established. Finally, although PBA modifies proteostasis-related pathways, its multiple biological activities prevent attribution of its therapeutic effects to a single mechanism.

## Conclusions

In conclusion, our findings identify impaired proteostasis as a novel additional pathogenic mechanism associated with the *GABRG2* mutation. Abnormal mutant γ2 subunit protein complexes altered proteasome activity and molecular chaperone homeostasis suggest that the effects of mutant subunits extend beyond impaired receptor trafficking. The ability of PBA and chaperone augmentation to modify components of these pathways provides a proof-of-concept for therapeutic strategies targeting protein homeostasis. By addressing upstream molecular abnormalities associated with protein metabolism, proteostasis-directed interventions may offer disease-modifying potential for a subset of genetic epilepsy.

## Acknowledgements

This work was supported by NIH R01 NINDS NS 121718 and CURE GABA_A_ to JQK. Thanks to Dr. Wangzhen Shen for her excellent assistance in troubleshooting for molecular and biochemical experiments. We are grateful for the support from Vanderbilt University Cell And Image Shared Resource.

## Author Contribution

Conception and design of the study: JQK; Data collection: EC, RE, AD, BZ, DS, AH, MD; Data analysis: JQK. Manuscript preparation: EC, JQK, KZ.

## Potential Conflicts of Interest

The authors have no potential conflicts of interest to disclosure.

We confirm that we have read the Journal’s position on issues involved in ethical publication and affirm that this report is consistent with those guidelines.

## Notes

### Competing Interest Statement

The authors have declared no competing interest.

## References

1 Maillard, P. Y. et al. Molecular and clinical descriptions of patients with GABA(A) receptor gene variants (GABRA1, GABRB2, GABRB3, GABRG2): A cohort study, review of literature, and genotype-phenotype correlation. Epilepsia 63, 2519–2533 (2022). 10.1111/epi.17336

2 Hernandez, C. C. et al. Dravet syndrome-associated mutations in GABRA1, GABRB2 and GABRG2 define the genetic landscape of defects of GABA(A) receptors. Brain Commun 3, fcab033 (2021). 10.1093/braincomms/fcab033

3 Hannan, S. et al. Differential Coassembly of α1-GABA(A)Rs Associated with Epileptic Encephalopathy. J Neurosci 40, 5518–5530 (2020). 10.1523/jneurosci.2748-19.2020

4 Song, Z. D. et al. 4-Phenylbutyrate Rescue in GABRA1 Variants Associated with Developmental Epileptic Encephalopathies: from Cell and Mouse Models to Human. bioRxiv (2026). 10.64898/2026.05.20.724359

5 Shi, Y. W. et al. Synaptic clustering differences due to different GABRB3 mutations cause variable epilepsy syndromes. Brain 142, 3028–3044 (2019). 10.1093/brain/awz250

6 Schweizer, C. et al. The gamma 2 subunit of GABA(A) receptors is required for maintenance of receptors at mature synapses. Mol Cell Neurosci 24, 442–450 (2003). 10.1016/s1044-7431(03)00202-1

7 Kang, J. Q. & Macdonald, R. L. Molecular Pathogenic Basis for GABRG2 Mutations Associated With a Spectrum of Epilepsy Syndromes, From Generalized Absence Epilepsy to Dravet Syndrome. JAMA Neurol 73, 1009–1016 (2016). 10.1001/jamaneurol.2016.0449

8 Somogyi, P., Fritschy, J. M., Benke, D., Roberts, J. D. & Sieghart, W. The gamma 2 subunit of the GABAA receptor is concentrated in synaptic junctions containing the alpha 1 and beta 2/3 subunits in hippocampus, cerebellum and globus pallidus. Neuropharmacology 35, 1425–1444 (1996). 10.1016/s0028-3908(96)00086-x

9 Shen, W. et al. 4-Phenylbutyrate promoted wild-type γ-aminobutyric acid type A receptor trafficking, reduced endoplasmic reticulum stress, and mitigated seizures in Gabrg2(+/Q390X) mice associated with Dravet syndrome. Epilepsia 65, 204–217 (2024). 10.1111/epi.17779

10 Kang, J. Q., Shen, W., Lee, M., Gallagher, M. J. & Macdonald, R. L. Slow degradation and aggregation in vitro of mutant GABAA receptor gamma2(Q351X) subunits associated with epilepsy. J Neurosci 30, 13895–13905 (2010). 10.1523/jneurosci.2320-10.2010

11 Nwosu, G. et al. 4-Phenylbutyrate restored γ-aminobutyric acid uptake and reduced seizures in SLC6A1 patient variant-bearing cell and mouse models. Brain Commun 4, fcac144 (2022). 10.1093/braincomms/fcac144

12 Kang, J. Q., Shen, W., Zhou, C., Xu, D. & Macdonald, R. L. The human epilepsy mutation GABRG2(Q390X) causes chronic subunit accumulation and neurodegeneration. Nat Neurosci 18, 988–996 (2015). 10.1038/nn.4024

13 Arain, F., Zhou, C., Ding, L., Zaidi, S. & Gallagher, M. J. The developmental evolution of the seizure phenotype and cortical inhibition in mouse models of juvenile myoclonic epilepsy. Neurobiol Dis 82, 164–175 (2015). 10.1016/j.nbd.2015.05.016

14 Jiang, S. et al. Early proteasome downregulation and dysfunction drive proteostasis failure in Alzheimer’s disease. Brain 148, 4372–4388 (2025). 10.1093/brain/awaf222

15 McNaught, K. S. & Jenner, P. Proteasomal function is impaired in substantia nigra in Parkinson’s disease. Neurosci Lett 297, 191–194 (2001). 10.1016/s0304-3940(00)01701-8

16 Kabashi, E., Agar, J. N., Strong, M. J. & Durham, H. D. Impaired proteasome function in sporadic amyotrophic lateral sclerosis. Amyotroph Lateral Scler 13, 367–371 (2012). 10.3109/17482968.2012.686511

17 Seo, H., Sonntag, K. C. & Isacson, O. Generalized brain and skin proteasome inhibition in Huntington’s disease. Ann Neurol 56, 319–328 (2004). 10.1002/ana.20207

18 Pobre, K. F. R., Poet, G. J. & Hendershot, L. M. The endoplasmic reticulum (ER) chaperone BiP is a master regulator of ER functions: Getting by with a little help from ERdj friends. J Biol Chem 294, 2098–2108 (2019). 10.1074/jbc.REV118.002804

19 Kozlov, G. & Gehring, K. Calnexin cycle - structural features of the ER chaperone system. Febs j 287, 4322–4340 (2020). 10.1111/febs.15330

20 Ozcan, U. et al. Chemical chaperones reduce ER stress and restore glucose homeostasis in a mouse model of type 2 diabetes. Science 313, 1137–1140 (2006). 10.1126/science.1128294

21 Yadav, R. et al. 4-Phenylbutyric acid attenuates endoplasmic reticulum stress-mediated polystyrene microplastic-induced nephrotoxicity in Wistar rats. Mol Biol Rep 53 (2026). 10.1007/s11033-026-12433-2

22 Kawada, K., Mimori, S., Kuramoto, N. & Uno, K. Prenatal 4-phenylbutyric acid administration during mid-gestation ameliorates ASD-like behaviors by reducing cortical endoplasmic reticulum stress in VPA-induced ICR and BTBR mouse models. AIMS Neurosci 13, 29–49 (2026). 10.3934/Neuroscience.2026002

23 Valshon, K., Kondrot, K., Uehara, H., Alexander, M. & Ichii, H. Use of Small Organic Molecules to Improve Pancreatic Beta Cell Resilience to IAPP-Induced Proteotoxic Stress. Int J Mol Sci 27 (2026). 10.3390/ijms27073004

24 Barbour, K., St dberg, T., Larsson, A., Dahlin, M. & Grinspan, Z. M. Parent-Reported Improvement in Seizure Control and Development After Phenylbutyrate Treatment in Children With STXBP1 and SLC6A1. Pediatr Neurol 182, 91–97 (2026). 10.1016/j.pediatrneurol.2026.06.012

25 Díaz-Gómez, A. et al. Glycerol Phenylbutyrate Treatment in a Pediatric Cohort of SLC6A1-Related Neurodevelopmental Disorder. Pediatr Neurol 184, 128–135 (2026). 10.1016/j.pediatrneurol.2026.08.015

26 Rubenstein, R. C., Egan, M. E. & Zeitlin, P. L. In vitro pharmacologic restoration of CFTR-mediated chloride transport with sodium 4-phenylbutyrate in cystic fibrosis epithelial cells containing delta F508-CFTR. J Clin Invest 100, 2457–2465 (1997). 10.1172/jci119788

27 Yam, G. H., Gaplovska-Kysela, K., Zuber, C. & Roth, J. Sodium 4-phenylbutyrate acts as a chemical chaperone on misfolded myocilin to rescue cells from endoplasmic reticulum stress and apoptosis. Invest Ophthalmol Vis Sci 48, 1683–1690 (2007). 10.1167/iovs.06-0943

28 Kubota, K. et al. Suppressive effects of 4-phenylbutyrate on the aggregation of Pael receptors and endoplasmic reticulum stress. J Neurochem 97, 1259–1268 (2006). 10.1111/j.1471-4159.2006.03782.x

29 Song, Z. D. et al. 4-Phenylbutyrate Rescue in GABRA1 Variants Associated with Developmental Epileptic Encephalopathies: From Cell and Mouse Models to Humans. Cells 15 (2026). 10.3390/cells15151327

30 DeLeeuw, M. B. et al. 4-Phenylbutyrate restored GABA uptake, mitigated seizures in SLC6A1 and SLC6A11 microdeletions/3p-syndrome: From cellular models to human patients. Epilepsy Res 210, 107514 (2025). 10.1016/j.eplepsyres.2025.107514

