## Supplementary figures and images for "Impaired Proteostasis and 4-phenybutyrate-based Restoration in *GABRG2* Associated Epileptic Encephalopathy"

### Supplementary Figure 1

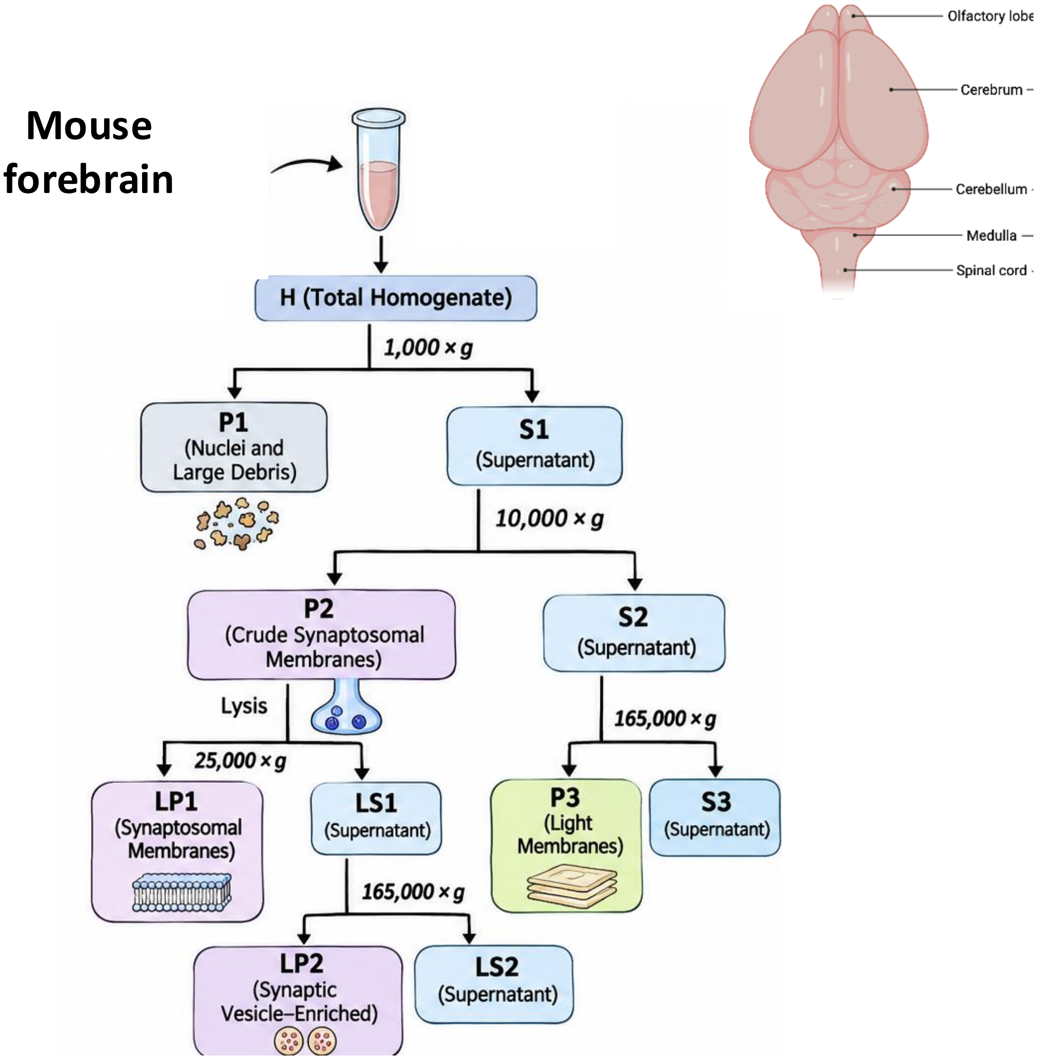


***Supplementary Figure 1.*** **Schematic Depiction of the Microsome Isolation Protocol**
